# Muscle synergies can modulate walking speed when combined with muscle reflex control

**DOI:** 10.64898/2026.12.16.773799

**Authors:** J. Rominger, E.K. Bunz, B.J. Fregly, D.F.B. Haeufle

## Abstract

Developing rehabilitation devices such as lower-limb exoskeletons requires extensive testing, for which neuromuscular simulations are a useful tool. Since gait modulation is a key feature of human locomotion, such simulations should cover different gait speeds and patterns. Reflex-based controllers generate robust, human-like locomotion, but modulating gait speed typically requires adapting numerous parameters. In this study, we investigate within predictive musculoskeletal simulations whether gait speed control and walk-to-run transitions can be achieved with a hybrid controller, combining muscle reflex-based feedback and muscle synergy-based feedforward control. With this architecture, separately optimized walking and running controllers modulate speed at 0.95–1.33 m/s and 1.81–2.08 m/s, respectively, by changing only one feedforward parameter. A third controller enables transitions from walking to running by modifying only the feedforward synergy activations. Simulated kinematics and ground reaction forces show moderate to high agreement with human data. These results demonstrate that a low-dimensional synergy representation is sufficient to modulate gait while preserving the stabilizing properties of a reflex controller. Separating both components provides a compact, biologically inspired framework for simulation-based development of rehabilitation devices, which could also incorporate patient-specific impairments such as hyperreflexia or altered synergies.

## I. Introduction

Neuromuscular modeling is a powerful tool for designing wearable rehabilitation robotics and testing their controls. It relies on biomechanically and dynamically feasible models, that reproduce human movement [1], [2]. Since these devices and their controllers must assist patients across different speeds and gait patterns, their development in simulation requires equally versatile locomotion controllers, which remains a fundamental challenge. Biology may provide valuable insight, as humans and animals generate robust and versatile locomotion in complex environments. Bio-inspired controllers might also enable a more realistic interaction between the neuromuscular simulation and a simulated robotic device. Muscle reflex-based controllers have shown to be promising in generating human-like gait [3], [4] with a rather simple control architecture, and can even produce hopping, running and backward walking [3].

An important limitation of classical reflex controllers is their fixed gait speed. Geyer & Herr [4] did not consider speed adaptation. Song et al. extended the model to generate walking at different speeds using pre-trained reflex parameter sets for acceleration, deceleration, and steady walking [5]. Others achieved speed modulation with reflex controllers [6], [7], but this often requires coordinated adjustment of many reflex gains, which complicates optimization and limits intuitive modulation. Furthermore, transitions between gait patterns such as walking and running are rarely addressed with reflex-based controllers; to our knowledge, only Bunz et al. achieved them [6].

Some of these limitations can be addressed by adding feedforward control to the reflex-based feedback controller, a biologically plausible extension [8]. This combination can increase robustness against step-down perturbations [9] and simplify gait speed modulation [10]. Feedforward commands can also activate muscle synergies rather than individual muscles, reducing the control space [11], [12]. Aoi et al. demonstrated that synergy modulation can regulate walking and running speed, but additionally relied on a feedback loop [11]. Closer to our approach, Williams et al. computed each muscle’s excitation as the weighted sum of a synergy-based feedforward and a reflex-based feedback component [12]. By fitting the feedback to account for differences between the feedforward component and motion capture data, they predicted individual walking dynamics, including post-stroke gait, of three previously unseen gait cycles with high accuracy. However, this approach does not allow continuous, robust walking simulations, and its ability to modulate gait was not tested.

Hence, it remains unclear whether synergy modulation alone can control gait speed and gait transitions.

In this work, we investigate whether muscle synergy modulation alone is sufficient to control gait speed and induce gait transitions while keeping the reflex controller and its gains fixed. Our controller combines synergy based feedforward control with individual muscle reflex based feedback control in a weighted sum. We demonstrate that our controller is capable of controlling the speed during walking and running by only adapting a single weight — the weight of feedforward synergy input — while keeping all other control parameters constant. Furthermore, the controller allows for transitioning from walking to running by adapting solely the muscle synergy activations (timing and/or amplitude).

## II. Methods

Our control approach combines individual muscle reflexes with synergistic feedforward control in a weighted sum (Fig. 1). Starting from pure reflex controllers [3], [4], we extracted one set of muscle synergies from simulated walking and one from simulated running. These synergies were used to reconstruct muscle stimulations as feedforward commands, and the reflex gains were optimized separately for walking, running and the walk-to-run transition to stabilize the hybrid controllers. Gait speed is then modulated by the feedforward weight without retraining the reflexes, and walk-to-run transitions are induced by switching the synergy waveforms from walking to running patterns.

**Fig. 1:**
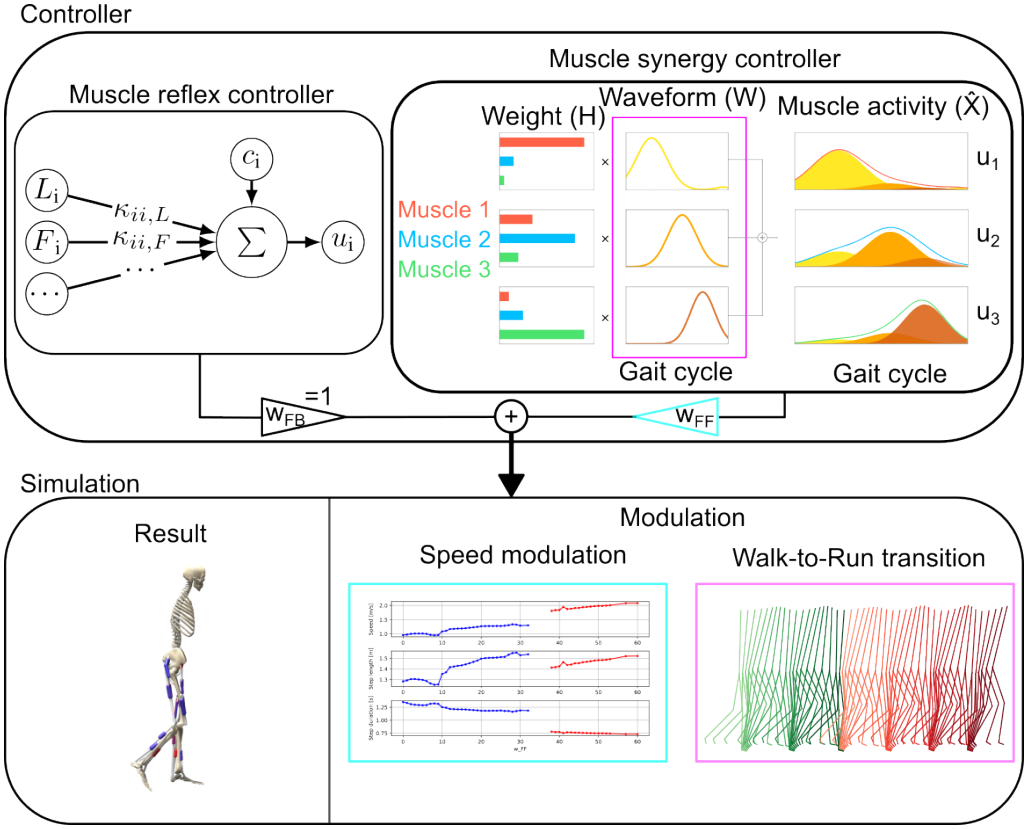
This figure illustrates the concept of the controller used in the study. Adjusting the parameter w_FF_ changes the speed of the generated gait, while the gait pattern itself can be manipulated by changing the basic waveforms used to generate muscle activity in the synergy controller. The parameter w_FB_ is kept constant at 1.

### A. Neuromusculoskeletal model

The predictive simulations were created with the open-source software Scone [13] and the proprietary plugin HyFyDy [14] to accelerate the optimizations. We used the 2-dimensional musculoskeletal model “H0918v3” provided by the Scone engine and described by Bunz et al. [3].

### B. Muscle reflex controllers

We used two muscle reflex controllers. The first, adapted from Geyer & Herr [4] and Geijtenbeek [13], is included in Scone and reproduces human joint kinematics during steady-state walking. It is a 2-state controller with different reflex gains for swing and stance phase. In the following, it is referred to as GH-controller. The second, taken from Bunz et al. [3] (Bunz-controller), is not state based and generates human-like locomotion without explicit knowledge of the gait phase. Walking data for synergy extraction were created with the GH-controller, as it produces more accurate walking than the Bunz-controller. Running data were created with the Bunz-controller, since no GH-controller parameter set for running is known.

The reflex-based activation 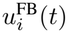 of muscle *i* is calculated as in Bunz et al. [3]:

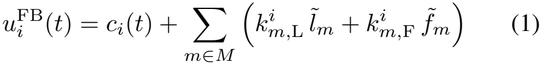

where *c*_*i*_(*t*) is a constant activation, *M* contains all muscles, and 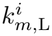 and 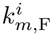 are the length and force gains of the reflex pathway from muscle *m* to muscle *i*. 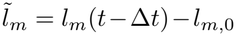 and 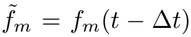 denote the muscle length and force delayed by the reflex time delay Δ*t*, with *l*_*m*,0_ as resting length, varying for each muscle. The GH-controller has two sets of the gains 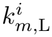 and 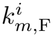, one for stance and one for swing. Additionally, it includes few vestibular reflexes of the hip muscles that help to balance the model: the muscle activity is based on the time-delayed pelvis tilt rather than length and force data of other muscles.

The reflex gains were optimized predictively (without tracking muscle activations or kinematics) using the Covariance Matrix Adaptation Evolution Strategy (CMA-ES) [15], a derivative-free method commonly used for muscle reflex controllers. For energy-efficient, human-like walking, the cost function penalized falling, knee forces, excessive ankle angles, high GRFs, (cubed) muscle activations and effort [16], while for running it rewarded stability and reaching a target velocity [3].

The walking and running movements generated with these controllers, referred to as “original simulation” (Fig. 6), were used for muscle synergy extraction to ensure that the muscle synergies fit the simplified human model.

### C. Muscle synergy extraction

The muscle synergy hypothesis proposes that muscle activations are generated by linearly combining a small set of basic waveform patterns (Fig. 1). These patterns are often extracted from electromyography (EMG) data. Here, we extracted them from the original simulations. Walking (1.05 m/s) and running (3.49 m/s) were each simulated once for 30 seconds and are shown as black lines in Fig. 6. The muscle activations were split into steps at the heelstrike of the respective leg. The first two steps and the last step of each leg were discarded, so that only steps from stable locomotion were kept. The data of each leg were stored in a matrix X containing the activation of each muscle over time.

Using nonnegative matrix factorization (NMF) [17], X was approximated as:

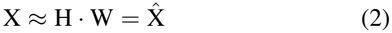

Both matrices are nonnegative: H contains the weight of each muscle in each synergy and W the time-dependent activation of each synergy. The approximation quality was evaluated with the variance accounted for, 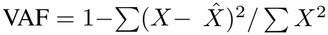. Following studies suggesting that 5 synergies suffice for walking and running [18]–[20], 5 synergies were extracted, with a VAF of at least 90% in all cases. Due to the symmetry of the controllers, synergies of both legs were nearly identical, so only the left leg synergies are used in the following. The mean synergy activation over a single step, W_*step*_, was extracted from W, and the reconstructed step 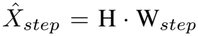 was used as feedforward component of the hybrid controller.

### D. Hybrid synergy and reflex controller

Since 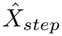 does not capture the full variability of a step, it cannot generate continuous stable walking on its own. Similar to Aoi et al., who added a simple reflex-based trunk balance controller [11], we combined the feedforward activation with the GH-controller and optimized its reflex gains to stabilize the model and compensate for the variance not captured by 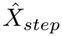.

The feedforward signal is sent in a periodic rhythm with constant frequency and resembles a central pattern generator (CPG). The chosen frequency is taken from the step duration of the gait simulation used to extract the synergies. Based on [19] the phase of the feedforward signal is reset with each heelstrike.

The total excitation *u*_*i*_(*t*) of each muscle *i* at time *t* is then calculated as a weighted sum of the feedforward signal 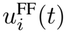 and the feedback signal 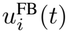:

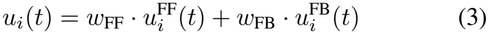

The weight *w*_FB_ was kept constant at one, while *w*_FF_ was varied.

### E. Walk-to-Run Transition

For the transition, shared synergies were extracted from walking and running data simultaneously, resulting in a shared H-matrix but separate activation patterns W_*walk*_ and W_*run*_. Since no reflex gains were found that allowed a stable transition when switching directly from walking to running, an intermediate pattern W_*transition*_ was constructed. As walking and running synergy activations differ notably by a temporal shift [11], [18], Δ*t* was determined for each synergy as the shift (0–99% of the time-normalized step) of the walking activation that maximized the cross correlation with the running activation. After shifting, the amplitude difference Δ*h* was considered, and both curves were merged with weight s = 0.5 (Fig. 2), so that W_*transition*_ lies halfway between W_*walk*_ and W_*run*_.

**Fig. 2:**
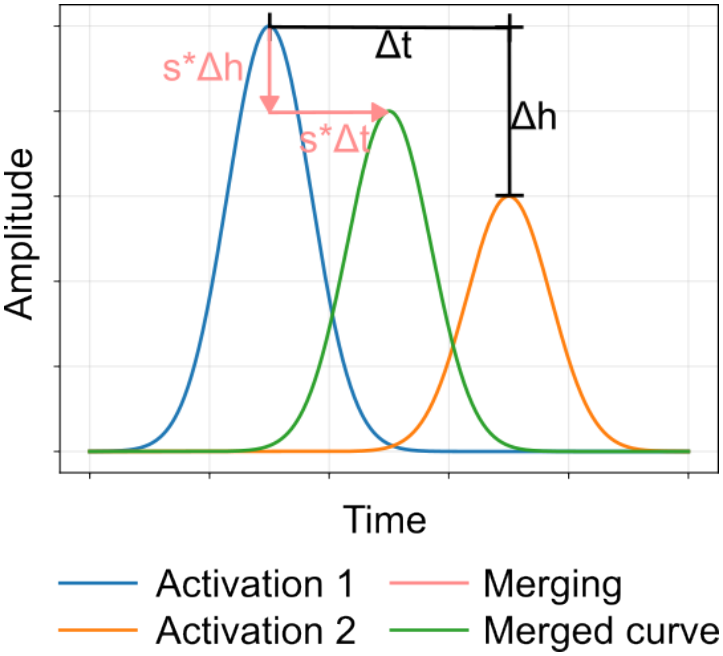
Merging of two synergy activations with time shift Δ*t* and amplitude change Δ*h*. The weight s ∈ [0,1] interpolates from the first (s = 0) to the second activation (s = 1).

### F. Controller optimization

We optimized three hybrid controllers: a walking, a running and a walk-to-run (WtR) controller. In each, the reflex gains of the GH-controller were optimized with CMA-ES, with manually chosen *w*_FF_ values between 0 and 1 in steps of 0.1. To increase robustness to different *w*_FF_, the walking and running controllers were optimized with two *w*_FF_ values, switching at the first heelstrike after 15 seconds. For each controller, the gain set that generated stable locomotion over the largest range of *w*_FF_ was selected, although other stable sets exist. Simulations lasted 30 seconds and were stopped early if the model fell.

The walking and running controllers used the walking and running synergies with the respective cost functions (Sec. II-B). The final gain sets were optimized with *w*_FF_ switching from 0.0 to 0.6 for walking and from 0.4 to 0.6 for running. Locomotion was considered stable if the model did not fall within 30 seconds.

The WtR controller was optimized for a target speed of 1.2 m/s with a penalty for falling and a constant *w*_FF_ of 0.4. The simulation was divided into three segments, switching at the first heelstrike after 10 and 20 seconds. The segments used the reconstructed walking, transition and running activations as feedforward signal, respectively. Due to the shorter segments, *w*_FF_ was not switched during training, and locomotion was considered stable if the model did not fall within a 10-second segment.

### G. Evaluation

For each controller, we evaluated the range of gait speed, step length and step duration (heelstrike to heelstrike of the same leg) over varying *w*_FF_. *w*_FF_ was changed both offline, i.e., kept constant per simulation, and online, i.e., switched at the first heelstrike after 15 seconds. In the WtR controller, *w*_FF_ was varied in one segment and kept at 0.4 in the other two. Gait speed was correlated with step length, step duration and *w*_FF_ using Spearman correlations, and the effect of step length and step duration on speed was assessed using standardized coefficients of a linear regression predicting speed.

Average step-wise joint angles and vertical ground reaction forces (GRFs) were compared with human data using Spearman correlations [11], [21], considered poor below 0.6, moderate between 0.6 and 0.8, and high above 0.8 [21]. As reference, we used the closest available speeds: walking data at 0.9–1.3 m/s [22] and running data at 2.78 m/s [23]. Walking was defined by a double stance phase and a multi-peaked vertical GRF, running by a flight phase and a single peak [24], [25]. In the WtR controller, the transition segment still shows a double stance phase but only a single GRF peak and was therefore compared to running data.

## III. Results

Our simulation results show that changing only the feedforward weight *w*_FF_ is sufficient to modulate gait speed in both walking and running. Furthermore, it is possible to transition from walking into running changing only the synergy activation waveform while keeping the reflexes constant.

With offline changes of *w*_FF_, the walking controller generates stable walking at 0.95 m/s to 1.33 m/s and the running controller stable running at 1.81 m/s to 2.08 m/s without re-optimizing the reflexes (Fig. 3A). Tab. I summarizes the ranges of speed, step length and step duration of all controllers. Stable running requires higher *w*_FF_ values than walking, i.e., a higher contribution of the synergies. In both controllers, gait speed increased with *w*_FF_, although, especially during walking, not monotonically.

**Fig. 3:**
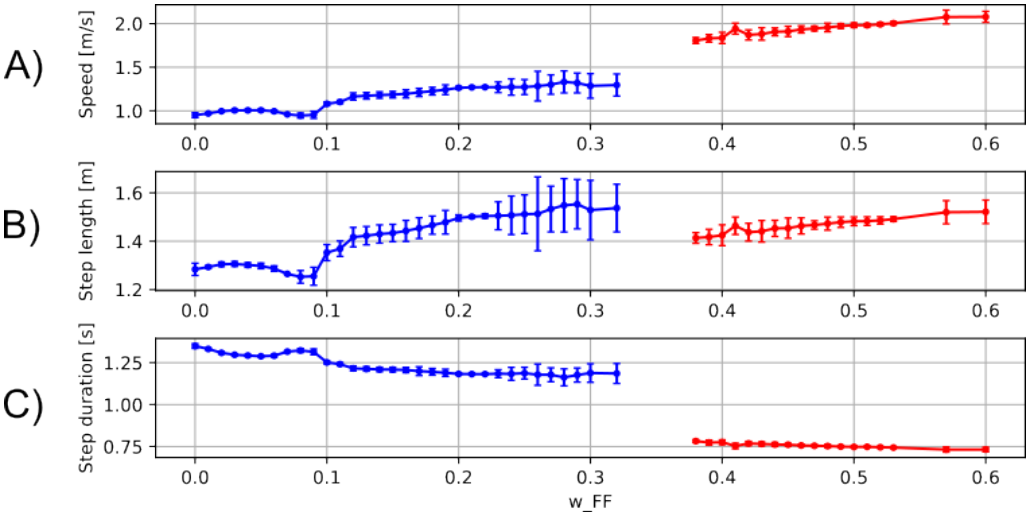
(A) Speed, (B) step length and (C) step duration of the walking (blue) and running (red) controllers for different w_FF_. Values are averaged over all complete steps; error bars show the standard deviation.

To test online changes, each *w*_FF_ value that generated stable walking or running in Fig. 3 was used as initial value and switched to a range of new values. The resulting speed after the switch is displayed in Fig. 5. It depends mainly on the new *w*_FF_ value and less on the initial one. In both controllers, speeds and *w*_FF_ values beyond the limits found with offline changes of *w*_FF_ can be reached, although not reliably. Except for a few cases at initial high values, the walking controller can switch towards the whole range of *w*_FF_ reached with offline changes, while the running controller is more limited. In general, switching from a higher to a lower *w*_FF_ during running often did not result in stable gait.

In both, the walking and the running controller, step length increases and step duration decreases with increasing speed (Fig. 3B and C). While the step lengths of running are also covered during walking, step duration is shorter during running in every stable simulation, indicating that the higher running speed is mainly due to shorter step durations. Gait speed correlates highly with step length, step duration and *w*_FF_ in the walking and running controllers (Tab. II), i.e., a higher *w*_FF_ generally results in higher speed with longer and shorter-duration steps. In the walking and running controllers, the effect size of step length is higher than that of step duration, indicating that the step length has a larger contribution to the speed changes than step duration.

Although the WtR controller primarily demonstrates the ability of the presented approach to switch gait patterns via the feedforward input, gait speed can still be adjusted with *w*_FF_ in each segment. However, the range of *w*_FF_ is noticeably smaller than in the other controllers (Tab. I), indicating lower robustness to changes in *w*_FF_. This also leads to a lower speed range during the walking segment than the walking controller generates. At constant *w*_FF_, the average step speed is lower during the transition and higher during running than during walking (Fig. 4). Step speed varies most in the running segment, mainly due to variations in step length. Except for step duration in the running segment, step length and duration correlate significantly with speed. Step length mostly has the larger effect size, but in the transition segment the effect size of step duration is drastically larger.

**Fig. 4:**
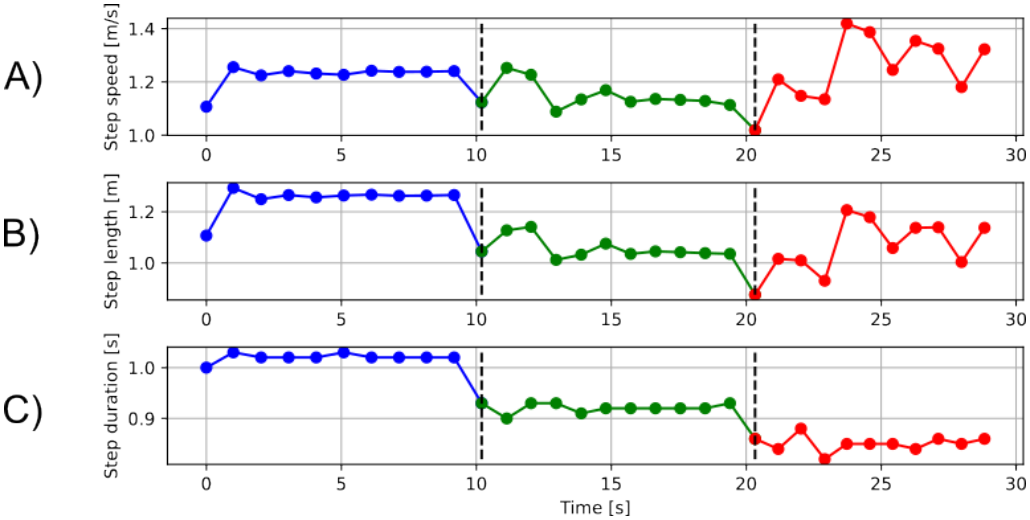
Step-wise (A) speed, (B) step length and (C) step duration of the WtR controller with w_FF_ = 0.4. Vertical lines separate the walking (blue), transition (green) and running (red) segments.

**Fig. 5:**
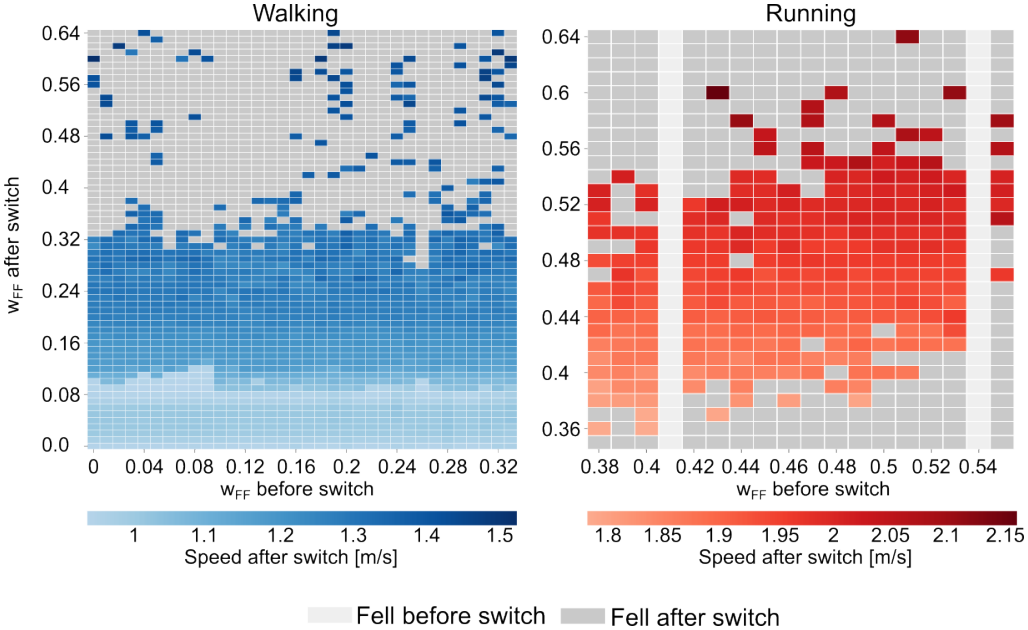
Walking and running speed after online changes of w_FF_ at the first heelstrike after 15 s.

Fig. 6 shows the ranges of joint angles and vertical GRFs over all stable *w*_FF_ values, with Spearman correlations to healthy data from literature. The walking controller correlates highly with human data at the hip (R=0.95) and knee (R=0.93), but only moderately at the ankle (R=0.69) and in the GRF (R=0.79). Instead of the classical two-peaked shape, its GRF shows a high initial peak followed by two to three lower peaks. The running controller correlates highly at the hip (R=0.88) and moderately at the knee (R=0.78), ankle (R=0.76) and in the GRF (R=0.76), which shows a single peak as in human running. All WtR segments correlate highly with human data at the hip, and the transition and running segments also at the knee. All other correlations are moderate. From walking to running, knee flexion and ankle dorsiflexion during stance increase, while the hip range of motion is highest during walking. The vertical GRF shows two peaks in the walking segment and a single peak in the other segments. Its first peak is higher in the walking segment than in the walking controller, and lower in the running segment than in the running controller.

**Fig. 6:**
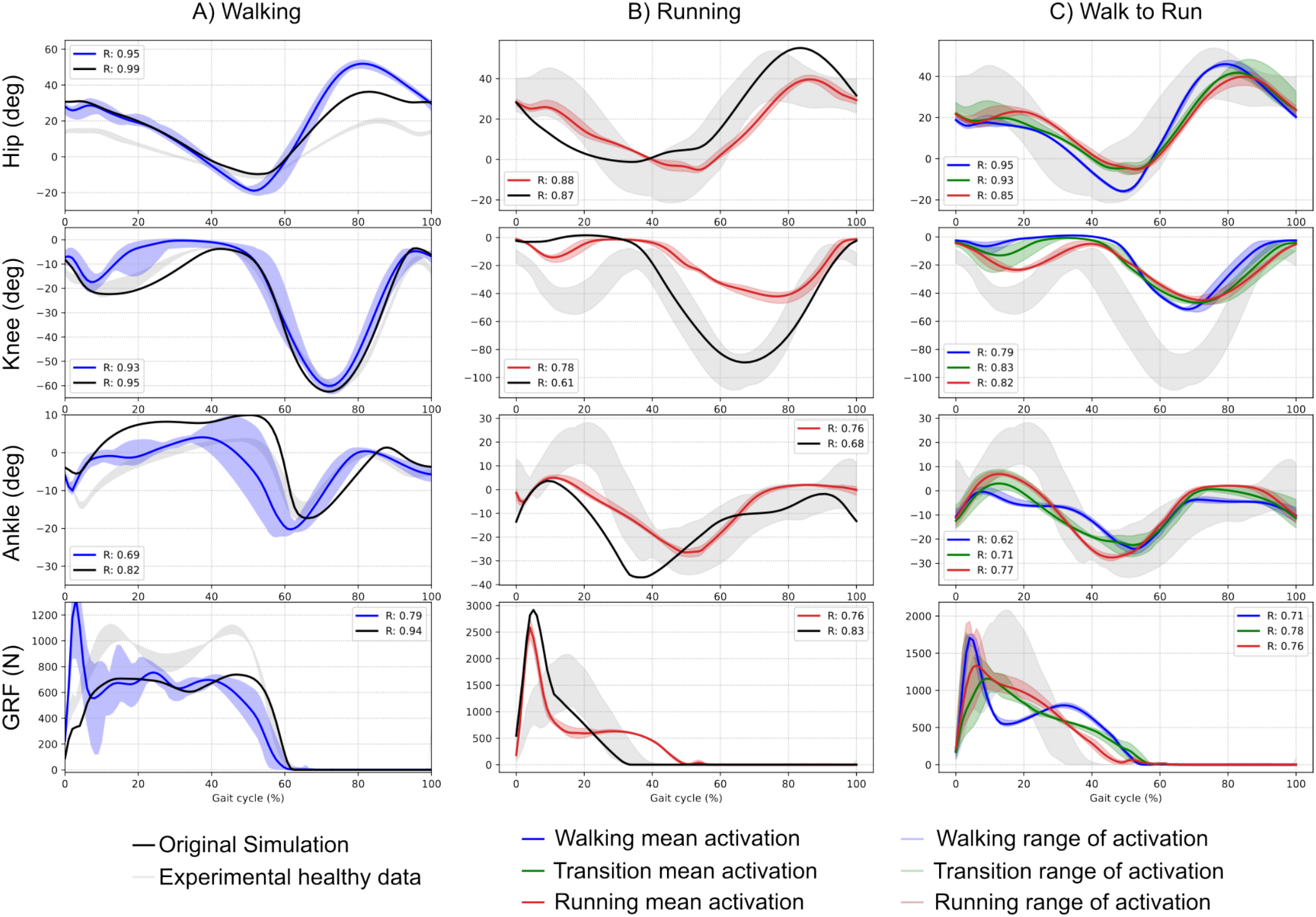
Mean and range over all w_FF_ of joint angles and vertical GRFs of the A) walking, B) running and C) WtR controllers. A) and B) also show the original simulations used for synergy extraction. R gives the Spearman correlation of each curve with the mean human data. For clarity, C) only shows human running data.

**TABLE I:** Range of gait parameters in the different controllers.

|  | Walking |  | Running |  | Walking to running |  |  |  |  |  |
|  |  |  |  |  | Walking |  | Transition |  | Running |  |
|  | Min | Max | Min | Max | Min | Max | Min | Max | Min | Max |
|---|---|---|---|---|---|---|---|---|---|---|
| *w*<sub>FF</sub> | 0 | 0.32 | 0.38 | 0.60 | 0.38 | 0.44 | 0.38 | 0.42 | 0.39 | 0.43 |
| Speed [m/s] | 0.95 | 1.33 | 1.81 | 2.08 | 1.23 | 1.43 | 0.99 | 1.67 | 0.86 | 1.47 |
| Step length [m] | 1.25 | 1.55 | 1.41 | 1.52 | 1.26 | 1.36 | 0.93 | 1.41 | 0.71 | 1.22 |
| Step duration [s] | 1.16 | 1.35 | 0.73 | 0.78 | 0.95 | 1.03 | 0.84 | 0.95 | 0.83 | 0.87 |

**TABLE II:** Spearman correlations R with speed (*p<0.05, **p<0.01) and standardized regression effect sizes E. No effect size is given for *w*_FF_, as it directly influences step length and step duration.

|  | Walking |  | Running |  | Walking to running |  |  |  |  |  |
|  |  |  |  |  | Walking |  | Transition |  | Running |  |
|  | R | E | R | E | R | E | R | E | R | E |
|---|---|---|---|---|---|---|---|---|---|---|
| Step length | 0.99** | 0.67 | 1** | 0.58 | 0.94** | 0.69 | 1** | 0.09 | 1.0** | 0.96 |
| Step duration | -0.96** | -0.30 | -1** | -0.40 | -1** | -0.18 | -1** | -0.98 | -0.43 | -0.09 |
| *w*<sub>FF</sub> | 0.96** | – | 0.97** | – | 1** | – | 1** | – | 0.83* | – |

## IV. DISCUSSION

The core insight of this work is, that with fixed reflex gains, gait speed can be controlled by the amplitude of feedforward synergy activation alone, and walk-to-run transitions can be induced by adapting the synergy activation waveforms. This decouples locomotor versatility from stabilization and enables simulating multiple speeds and gaits with a single controller, e.g., to evaluate wearable rehabilitation devices such as exoskeletons or prostheses across conditions without re-optimization.

Our architecture is inspired by [12], but combined with more physiological reflex controllers [3], [4]. Unlike in [11], our reflex controller is not directly involved in speed modulation and the reflexes contribute to the activity of all muscles, not only at the hip and ankle joints. While pure reflex controllers often require re-tuning many gains to change speed [5], [6], few hybrid controllers have demonstrated speed modulation. Dzeladini et al. modulated walking speed (0.8–1.4 m/s) with two parameters of a central pattern generator, but did not show running [10]. Aoi et al. achieved walking (1.2–1.6 m/s) and running (1.6–2.0 m/s) with seven parameters [11]. Although our speed ranges are smaller (0.95–1.33 m/s walking, 1.81–2.08 m/s running), speed is modulated by a single parameter, and walk-to-run transitions are achieved by changing only the feedforward signal, without re-optimizing the reflexes.

During training of our controllers, we also found reflex gain sets for the walking controller that can generate a higher speed range (0.9–1.5 m/s) with a more linear relationship between the feedforward weight w_FF_ and the speed. Additionally, we found that using the Bunz-controller as feedback component for the hybrid controller could generate a running movement with 2.47–2.78 m/s. This shows that our control approach can result in even higher speed ranges by altering some of the design choices made for the clarity and consistency of this paper, such as the utilized reflex controllers ([4] vs. [3]). The gap between the walking and running speed is therefore not systematic, it is based on the selection process of the results presented in this paper, i.e., the controller that spans the biggest range of w_FF_ values that create stable locomotion.

Gait speed was modulated in our controller by changing the feedforward weight *w*_FF_, which effectively amplifies the feedforward signal. Since synergy muscle weights are non-negative, this amplifies muscle activities without inhibiting any. Speed was modulated with both offline and online changes of *w*_FF_. Online changes reached slightly larger speed changes, presumably because the preceding simulation leads to differing initial states, whereas all offline simulations start from the same state.

As shown in Tab. II, *w*_FF_ correlates positively with gait speed in every controller, i.e., higher synergistic activation results in higher speeds. The effect sizes show that this is mainly driven by step length. Consistently, further muscle analysis showed that activity increased with speed mainly in the ankle plantarflexors before push-off and in the hamstrings during stance, both of which have been associated with increasing step length [7]. In the walking controller, the largest kinematic changes with speed occur at the ankle during late stance (40–60%), while the hip angle remains nearly constant during stance, suggesting that acceleration results mainly from increased push-off. Surprisingly, joint angles and GRFs barely changed with speed during running.

The transition from walking to running results in two major changes: the vertical GRF curve morphs from a two-peak-shape to a one-peak-shape and instead of a double stance phase a flight phase emerges. Following the idea of Hase et al. [26], the transition was performed in phases. Fig. 6 shows a single-peak GRF already in the transition phase, while the flight phase appears only in the final running phase.

The correlation to human data of the original reflex controllers used for synergy extraction is higher for walking (R ≥ 0.8) than for running (R ≥ 0.6). Our hybrid controllers show moderate to high correlations with human data, with particularly high agreement at the hip (R ≥ 0.85). Compared to the original controllers, correlations are lower in the walking controller (R ≥ 0.69) but higher in the running controller (R ≥ 0.75). Note that neither the original nor the hybrid controllers tracked human kinematics; the kinematics emerged from the control architecture. The correlation could presumably be increased with a different optimization approach (e.g., [12]), but this was not our objective. Although walking and running synergies were extracted from different controllers, we do not expect this to affect our results, as the synergy extraction is independent of the controller that generated the muscle activations.

There is a significant correlation between w_FF_ and gait speed, that allows for limited speed control of the simulation. We believe the non-monotonicity of the w_FF_-speed translation is caused by an adaptation of the reflexes to the synergistic muscle activations at certain values of w_FF_, that causes alternate stable walking solutions to emerge. In the walking controller, we found that the most drastic change in gait speed (at w_FF_ = 0.09, Fig. 3) aligns with a change in gait pattern, that is caused by a short contact of the swinging foot with the ground, subsequently triggering a muscle activation. A high-level controller like a look-up table or a PID controller could be used for more accurate speed control. While our hybrid controller is able to modulate gait speed in the walk-to-run simulation, the range of values for w_FF_ parameters to generate stable gait is reduced in each segment compared to the other two controllers. We believe this is due to the fact that the reflex controller was optimized to support both, walking and running, rather than a higher range of w_FF_ values. Furthermore, the w_FF_ parameters were kept constant during the training of the WtR controller, while it was varied in the other controllers to increase the robustness to changes in w_FF_.

The proposed control architecture separates gait stabilization from gait modulation, allowing locomotor behavior to be adapted through a low-dimensional set of feedforward parameters while maintaining a fixed feedback controller. For the simulation-based development of rehabilitation devices, this enables testing device controllers across different gait speeds with a single locomotion controller. Beyond healthy gait, the separation might also allow modeling patient characteristics independently in either component, e.g., hyper-reflexia by altering reflex gains or impaired motor control by reduced or merged synergies, as observed after stroke [27], [28]. Future work might even model rehabilitation progress itself, e.g., through changes in synergy structure observed after locomotor training [29].

## V. Acknowledgment

Parts of this paper were checked for grammar and spelling using Claude, ChatGPT and Qwen 3 30B.

## References

[1] V. Firouzi, A. Seyfarth, S. Song, O. von Stryk, and M. Ahmad Sharbafi, “Biomechanical models in the lower-limb exoskeletons development: a review,” Journal of NeuroEngineering and Rehabilitation, vol. 22, no. 1, p. 12, Jan. 2025. [Online]. Available: 10.1186/s12984-025-01556-5

[2] E. P. Grabke, K. Masani, and J. Andrysek, “Lower Limb Assistive Device Design Optimization Using Musculoskeletal Modeling:A Review,” Journal of Medical Devices, vol. 13, no. 040801, Oct. 2019. [Online]. Available: 10.1115/1.4044739

[3] E. K. Bunz, D. F. B. Haeufle, S. Schmitt, and T. Geijtenbeek, “A spinal network of proprioceptive reflexes can produce a variety of bipedal gaits,” Communications Biology, vol. 9, no. 1, p. 36, Dec. 2025.

[4] H. Geyer and H. Herr, “A Muscle-Reflex Model That Encodes Principles of Legged Mechanics Produces Human Walking Dynamics and Muscle Activities,” IEEE Transactions on Neural Systems and Rehabilitation Engineering, vol. 18, no. 3, pp. 263–273, Jun. 2010.

[5] S. Song and H. Geyer, “Regulating speed and generating large speed transitions in a neuromuscular human walking model,” in 2012 IEEE International Conference on Robotics and Automation. St Paul, MN, USA: IEEE, May 2012, pp. 511–516.

[6] E. K. Bunz, A. J. Bruel, A. J. Ijspeert, and S. Schmitt, “Modulating reflexes enables speed control in simulated human walking and running,” Scientific Reports, vol. 16, no. 1, p. 13028, Apr. 2026.

[7] A. D. Russo, D. Stanev, S. Armand, and A. Ijspeert, “Sensory modulation of gait characteristics in human locomotion: A neuromusculoskeletal modeling study,” PLOS Computational Biology, vol. 17, no. 5, p. e1008594, May 2021.

[8] A. Patla, “Strategies for dynamic stability during adaptive human locomotion,” IEEE Engineering in Medicine and Biology Magazine, vol. 22, no. 2, pp. 48–52, 2003.

[9] D. F. B. Haeufle, B. Schmortte, H. Geyer, R. Müller, and S. Schmitt, “The Benefit of Combining Neuronal Feedback and Feed-Forward Control for Robustness in Step Down Perturbations of Simulated Human Walking Depends on the Muscle Function,” Frontiers in Computational Neuroscience, vol. 12, Oct. 2018.

[10] F. Dzeladini, A. Ijspeert, and J. van den Kieboom, “The contribution of a central pattern generator in a reflex-based neuromuscular model,” Frontiers in Human Neuroscience, vol. 8, Jun. 2014.

[11] S. Aoi, T. Ohashi, R. Bamba, S. Fujiki, D. Tamura, T. Funato, K. Senda, Y. Ivanenko, and K. Tsuchiya, “Neuromusculoskeletal model that walks and runs across a speed range with a few motor control parameter changes based on the muscle synergy hypothesis,” Scientific Reports, vol. 9, no. 1, p. 369, Jan. 2019.

[12] S. Williams, G. Li, and B. J. Fregly, “Synergy feedback control predicts walking across multiple cycles,” bioRxiv preprint, 2026. [Online]. Available: 10.64898/2026.03.02.709098

[13] T. Geijtenbeek, “Scone: Open source software for predictive simulation of biological motion,” Journal of Open Source Software, vol. 4, no. 38, p. 1421, 2019.

[14] T. Geijtenbeek, “The HyFyDy simulation software,” 11 2021, https://hyfydy.com.

[15] N. Hansen, S. D. Müller, and P. Koumoutsakos, “Reducing the time complexity of the derandomized evolution strategy with covariance matrix adaptation (cma-es),” Evolutionary computation, vol. 11, no. 1, pp. 1–18, 2003.

[16] J. M. Wang, S. R. Hamner, S. L. Delp, and V. Koltun, “Optimizing locomotion controllers using biologically-based actuators and objectives,” ACM Trans. Graph., vol. 31, no. 4, pp. 25:1–25:11, Jul. 2012.

[17] W. Liu, N. Zheng, and Q. You, “Nonnegative matrix factorization and its applications in pattern recognition,” Chinese Science Bulletin, vol. 51, no. 1, pp. 7–18, Jan. 2006. [Online]. Available: http://link.springer.com/10.1007/s11434-005-1109-6

[18] G. Cappellini, Y. P. Ivanenko, R. E. Poppele, and F. Lacquaniti, “Motor Patterns in Human Walking and Running,” Journal of Neurophysiology, vol. 95, no. 6, pp. 3426–3437, Jun. 2006.

[19] S. Aoi, N. Ogihara, T. Funato, Y. Sugimoto, and K. Tsuchiya, “Evaluating functional roles of phase resetting in generation of adaptive human bipedal walking with a physiologically based model of the spinal pattern generator,” Biological Cybernetics, vol. 102, no. 5, pp. 373–387, May 2010.

[20] M. Sartori, L. Gizzi, D. G. Lloyd, and D. Farina, “A musculoskeletal model of human locomotion driven by a low dimensional set of impulsive excitation primitives,” Frontiers in Computational Neuroscience, vol. 7, Jun. 2013.

[21] A. Gkrekidis, G. Giarmatzis, D. Menychtas, E. Karakasis, V. Gourgoulis, M. Michalopoulou, I. Smilios, H. T. Douda, G. C. Sirakoulis, and N. Aggelousis, “Clinical Validation of Estimated Muscle Activations during Phases of Elderly Gait,” Biomechanics, vol. 3, no. 4, pp. 552–560, Dec. 2023.

[22] J. Camargo, A. Ramanathan, W. Flanagan, and A. Young, “A comprehensive, open-source dataset of lower limb biomechanics in multiple conditions of stairs, ramps, and level-ground ambulation and transitions,” Journal of Biomechanics, p. 110320, 2021.

[23] B. Van Hooren and K. Meijer, “Dataset of running kinematics, kinetics and muscle activation at different speeds, surface gradients, cadences and with forward trunk lean,” Data in brief, vol. 54, p. 110312, 2024.

[24] E. B. Lohman, K. S. Balan Sackiriyas, and R. W. Swen, “A comparison of the spatiotemporal parameters, kinematics, and biomechanics between shod, unshod, and minimally supported running as compared to walking,” Physical Therapy in Sport, vol. 12, no. 4, pp. 151–163, 2011.

[25] H. Geyer, A. Seyfarth, and R. Blickhan, “Compliant leg behaviour explains basic dynamics of walking and running,” Proceedings of the Royal Society B: Biological Sciences, vol. 273, no. 1603, p. 2861, 2006.

[26] K. Hase and T. Yokoi, “Computer Simulation Study of Human Locomotion with a Three-Dimensional Entire-Body Neuro-Musculo-Skeletal Model,” JSME International Journal Series C Mechanical Systems, Machine Elements and Manufacturing, vol. 45, no. 4, pp. 1065–1072, 2002.

[27] V. C. K. Cheung, A. Turolla, M. Agostini, S. Silvoni, C. Bennis, P. Kasi, S. Paganoni, P. Bonato, and E. Bizzi, “Muscle synergy patterns as physiological markers of motor cortical damage,” Proceedings of the National Academy of Sciences, vol. 109, no. 36, pp. 14 652–14 656, Sep. 2012.

[28] D. J. Clark, L. H. Ting, F. E. Zajac, R. R. Neptune, and S. A. Kautz, “Merging of healthy motor modules predicts reduced locomotor performance and muscle coordination complexity post-stroke,” Journal of Neurophysiology, vol. 103, no. 2, pp. 844–857, 2010, pMID: 20007501.

[29] R. L. Routson, D. J. Clark, M. G. Bowden, S. A. Kautz, and R. R. Neptune, “The influence of locomotor rehabilitation on module quality and post-stroke hemiparetic walking performance,” Gait & Posture, vol. 38, no. 3, pp. 511–517, Jul. 2013.

